# ILRLSVDA: A semi-supervised learning method for virus-drug association prediction

**DOI:** 10.64898/2026.12.07.771880

**Authors:** Yue Wang, Beier Li, Qianyu Zhang, Yuhan Fan, Zhongming Xie, Yong Tang

## Abstract

Viruses repeatedly cause major global health crises and continue to pose significant threats to human populations. However, traditional drug discovery has long cycles and substantial costs, emphasizing the urgent need for developing computational models to identify potential interactions between drugs and viruses. To address these challenges, we propose a novel model called Improved Laplacian Regularized Least Squares for Virus-Drug Association prediction (ILRLSVDA). ILRLSVDA conducts Centered Kernel Alignment with Multiple Kernel Learning to gain integrated virus and drug similarity matrix. The adjacency matrix is subsequently refined using the Weighted K-Nearest Known Neighbors (WKNKN) algorithm to improve its quality, which refines the matrix by incorporating known interactions. Finally, we propose an optimization framework based on least squares with Laplacian regularization, which iteratively solves for the prediction score matrix. Benchmarking experiments across three datasets reveal that ILRLSVDA achieves enhanced predictive accuracy compared with several recent methods. Furthermore, drug candidates for the SARS virus, SARS-CoV-2 and HCV were validated through literature evidence, confirming the accuracy and practical utility of the ILRLSVDA.

## 1. Introduction

Coronaviruses (CoVs) are significant pathogens that impact human health and various animal species, causing diseases of the respiratory, gastrointestinal, and central nervous systems and the liver (1). Following the outbreak of severe acute respiratory syndrome (SARS) in 2003 and the appearance of Middle East respiratory syndrome (MERS) in 2012, the zoonotic potential of CoVs, defined as their capacity to spread from animals to humans, has been well documented (2, 3). The consistent emergence and outbreaks of viruses serve as reminders that highlight their persistent global health threat (4). Factors such as climate change, ecological shifts, and increasing human-animal interactions are expected to further facilitate the emergence of novel viral outbreaks in the future (5). Therefore, accelerating the development of effective antiviral drugs specifically targeting emerging zoonotic viruses is critically important.

The development of novel therapeutic agents necessitates significant investments in time and resources (6). Extensive research underscores the fact that the realization of a proven novel drug generally expenses amount to billions of dollars, accompanied by an average duration of 10--15 years from its inception to successful market launch (7). The conventional paradigm of drug development relies heavily on experiments that are not only time intensive and financially burdensome but also full of uncertainty (8), thereby providing expedited development of efficacious novel drugs for various viruses, which is a formidable challenge. Therefore, implementing innovative approaches to expedite the drug discovery process is crucial. Due to its capacity to expedite drug discovery process while lowering expenses and mitigate risks, drug repurposing is increasingly recognized as an effective and promising computational strategy (8).

Computational approaches can help prioritize potential drug candidates, thereby guiding experimental validation more efficiently. By streamlining the search space for drug-virus interactions, these methods enable rapid identification of promising candidates while significantly reducing the experimental workload (9). In response to the pressing demand for effective antiviral treatments, multiple computational methods for predicting drug-virus associations have emerged, which are broadly categorized into three main groups: network-based approaches, machine learning-based methods, and deep learning-based strategies.

Recent research has witnessed the emergence of various network-based approaches for inferring drug-virus interactions (10), which are leveraged to learn the topological characteristics of networks and reposition potential antivirus drugs. Shen *et al*. (11) developed a comprehensive Virus-Drug Association (VDA) identification framework that integrates Laplacian Regularized Least Squares and an unbalanced birrandom walk, leveraging virus genomic sequences, drug chemical structures, and Gaussian interaction profile kernel similarity to predict potential therapeutic compounds. In a subsequent study, Zhu *et al*. (12) introduced the WPCMF, an innovative microbe-drug association prediction framework that combines weighted profile analysis with collaborative matrix factorization, utilizing both Gaussian interaction profile kernels and canonical SMILES-based chemical similarity measures to construct an integrated drug similarity matrix for discovering novel therapeutic applications. Following these advances, Peng’s research group (13) established a novel prediction framework by constructing a heterogeneous network from manually assembled VDA datasets and integrated similarity metrics, implementing a specialized restart random walk algorithm (VDA-RWR) to explore prospective therapeutic agents targeting SARS-CoV-2.

In recent experiments on antiviral drug repositioning, machine learning methods have become prevalent. Peng *et al*. (14) introduced VDA-RLSBN, a drug repositioning framework that combines regularized least squares classification with bipartite local modeling and neighbor association analysis, leveraging viral genomic sequences and drug structural information from known virus-drug interactions to identify potential therapeutic compounds against specific viruses. Meng *et al*. (15) presented SCPMF, which utilizes the weighted similarity between drug chemical structures and viral genomic sequences as conditions. A similarity-constrained probability method is subsequently applied to decompose the drug-virus interaction space into a latent feature matrix. This approach enhances the predictive accuracy of newly established associations. Ma *et al*. (16) established WHAIMC, which synergistically combines weighted hypergraph learning with adaptive inductive matrix completion, leveraging multidimensional data, including chemical structures, drug targets, and genomic sequences, to capture higher-order relationships while dynamically optimizing similarity metrics through adaptive learning mechanisms. Zhu *et al*. (17) developed a novel strategy that harnesses an integrated drug knowledge graph architecture, employing both path-based analysis and embedding techniques to transform comprehensive pharmaceutical knowledge into machine learning-compatible representations for identifying potential therapeutic applications.

In addition, deep learning has been applied extensively. Zhang *et al*. (18) presented AntiViralDL, a self-supervised learning model that leverages a light graph convolutional network and contrastive learning techniques on integrated virus-drug association datasets, employing novel noise-based data augmentation in the embedding space to increase the prediction accuracy for virus-drug interactions. Su *et al*. (19) proposed VDA-DLCMNMF to enhance drug repurposing by initializing drug and virus representations through latent feature vectors, followed by graph convolutional network optimization to generate refined entity embeddings for predicting novel therapeutic associations with emerging viral targets. Deepthi K. *et al*. (20) presented a hybrid computational approach that leverages a deep learning architecture to process merged drug-virus similarity features, utilizing convolutional neural networks for advanced feature learning, followed by extreme gradient boosting algorithms to evaluate and rank latent antiviral compounds for SARS-CoV-2 treatment. Huang *et al.*(21) introduced DeepCoVDR, which employs graph transformers and cross-attention mechanisms to predict COVID-19 drug responses, initially leveraging cancer datasets for pretraining before fine-tuning on limited SARS-CoV-2 data while integrating drug-cell line interactions through a sophisticated neural architecture that combines feature representations for enhanced prediction accuracy. Md Kamrul Islam *et al*. (22) proposed a model that harnesses ensemble-based knowledge graph embedding techniques to extract comprehensive latent features from a COVID-19-focused knowledge network, feeding these refined representations into a deep learning model to predict novel therapeutic applications. Long *et al*. (23) devised HGATDVA, which utilizes a heterogeneous graph attention network to integrate diverse biomedical data sources, containing chemical structures, genomic sequences, and viral protein information, implementing a dual-graph architecture with self-enhanced attention mechanisms and a novel triaggregator neural network to comprehensively model drug-virus associations.

The existing methods face challenges in leveraging negative sample information and encounter difficulties in making novel predictions (24). Additionally, the high computational cost of these models results in prolonged processing times (25). To address these challenges, we present an Improved Laplacian Regularized Least Squares for Virus-Drug Association prediction (ILRLSVDA) approach to obtain virus-drug associations. Specifically, we utilized Centered Kernel Alignment with Multiple Kernel Learning (CKA-MKL) to integrate multiple types of similarities, including the genomic sequence similarity for viruses, the chemical structure similarity for drugs, and the Gaussian interaction profile kernel similarity. Next, we constructed the adjacency matrix *Y* by incorporating known virus-drug associations. The Weighted K-Nearest Known Neighbors (WKNKN) approach was then applied to update *Y*, producing an enhanced adjacency matrix. Finally, the objective function was minimized via the proposed ILRLSVDA method to generate the prediction score matrix.

There are three innovation points for our model:

- First, the CKA-MKL method was adopted to optimize the weights of multiple kernels and establish an integrated similarity kernel, which integrates similarity information more efficiently.
- Second, the advanced WKNKN method was incorporated to bolster information propagation within our framework. This technique effectively augments the information flow through the adjacency and similarity matrices, addressing the issue of data sparsity and thereby improving the overall predictive ability of ILRLSVDA.
- Third, our model possesses the unique ability to predict drugs associated with novel viruses, paving the way for rapid response strategies in the face of emerging viral outbreaks.

To assess the performance of ILRLSVDA, we conducted 5-fold cross-validation (5-CV) and leave-one-out cross-validation (LOOCV) on three datasets. In comparison with existing methods, the ILRLSVDA method achieves superior performance in terms of the AUC and AUPR values in most comparisons. Furthermore, in a case study, we validated the ILRLSVDA for predicting drugs associated with HCV, SARS-CoV-2 and SARS. The results showed that most of the top ten predicted drugs had supporting evidence. These results underscore the reliability of our model in predicting virus-drug associations.

## 2. Materials and methods

### 2.1 Problem definition

In our research, predicting drug-virus associations can be formulated as a link prediction problem within a bipartite network of drugs and viruses. In this context, the drug set is denoted as 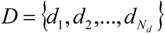, where *nd* represents the number of drugs, and the virus nodes are represented as 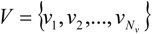, with n*v* being the number of viruses. The edges in this bipartite network capture the associations between drugs and viruses, which are encoded in an adjacency matrix 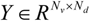. Specifically, *Y_i_*_,*j*_ = 1 indicates that an association exists between virus *v_i_* and drug *d_j_*, whereas *Y_i_*_,*j*_ = 0 denotes the absence of the association. The research goal is to establish a predictive model to generate a prediction score matrix with identical dimensions matching *Y* to reveal unidentified drug-virus associations.

### 2.2 Drug and virus similarity matrix

We downloaded the full-genome sequences of viruses from NCBI and calculated virus genomic sequence similarity matrices 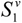 via MAFFT multiple sequence alignment software (15).

The similarity between drugs 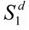 is quantified on the basis of their chemical structures. Drug structural information, encoded in SMILES format, is retrieved from DrugBank, and Open Babel v2.3.1 is used to calculate the Molecular Access System (MACCS) keys for each drug. The Tanimoto index is subsequently employed to quantify the relatedness between two drugs (19). The Tanimoto index is defined as the proportion of bits that are simultaneously 1 in the MACCS fragment bit-strings sets of both drugs.

Given that drugs with common related viruses are likely to share similarities, we separately calculate Gaussian interaction profile kernel similarity to represent the similarities among drugs and viruses. We utilize the indicator vector *IP*(*v_i_*) to denote the profile of a virus, which reflects the existence of known associations between *v_i_* and each virus. The Gaussian interaction profile kernel similarity 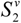 for virus *v_i_* with *v_j_* is determined as follows.

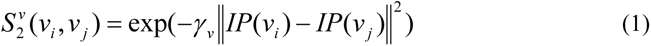

where *γ_v_* serves to regulate the kernel bandwidth, with its definition given below:

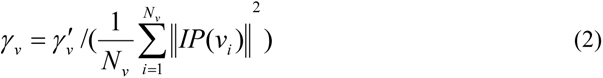

The Gaussian interaction profile kernel similarity 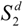 linking drugs *d_i_* with *d_j_* is defined as

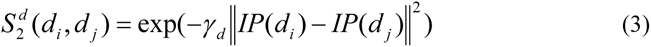

where *γ_d_* serves to regulate the kernel bandwidth, with its definition given below:

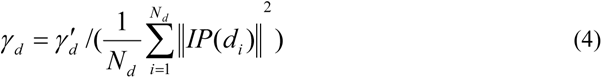

### 2.3 CKA-MKL

Through the aforementioned steps, we obtain several drug-virus similarity kernels. To integrate these kernels, we apply the Centered Kernel Alignment with Multiple Kernel Learning (CKA-MKL) model (26, 27). The model optimizes the weights of various kernels to construct an integrated similarity kernel through a linear combination, which maximizes the alignment among the label space and the kernels. The formulation of CKA-MKL’s objective function is as follows:

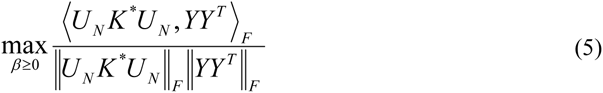

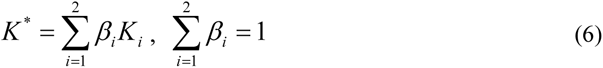

where ⟨·,·⟩ denotes the Frobenius inner product and ||·||*_F_* represents the Frobenius norm. The matrix 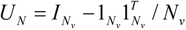 is the centering matrix, where 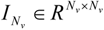 is the identity matrix, and 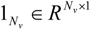 denotes a matrix of ones. The coefficients *β_i_* represent the weights of the kernels 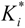. Specifically, we use 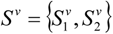 to represent different kernels in the virus space. By solving the objective function, we obtain the optimal weights *β_i_*. Finally, we construct the integrated similarity kernel for viruses through a linear combination.

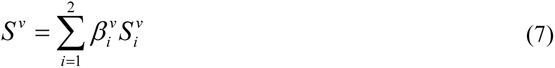

Similarly, 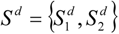 is used to denote different kernels in the drug space, and the final drug integrated similarity matrix is

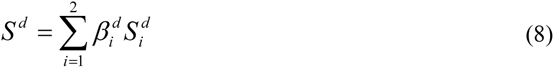

### 2.4 WKNKN for viruses and drugs

Considering the high sparsity of the adjacency matrix *Y* (770/(69×128) = 8.79%), we utilize Weighted K-Nearest Known Neighbors (WKNKN) to infer the likelihood scores of unknown virus-drug pairs by leveraging the neighborhood information of known associations (28). The following steps are used to replace *Y_i,j_* = 0 with continuous values ranging from 0 to 1.

First, for each virus *v_q_*, an interaction profile is derived on the basis of its similarity to its *K-*nearest known viral neighbors.

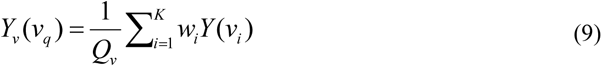

where *v*_1_ to *v_k_* are the viruses with the highest similarity to *v_q_*, arranged in descending order.

The weight factor *w_i_* is calculated as follows.

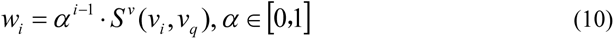

where α is a decay term and where *S ^v^*(*v_i_*, *v_q_*) represents the similarity between viruses *v_i_* and *v_q_*. The normalization factor *Q_v_* is defined as

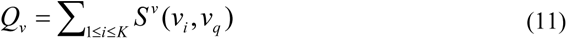

Second, we obtain the interaction patterns of drug *d_q_* and its *K-*nearest known drugs via the same method.

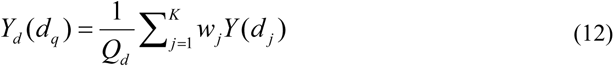

where *Q_d_* is the normalization factor for drugs. Next, we integrate *Y_v_* and *Y_d_* and replace *Y_i,j_* with related likelihood scores. Ultimately, the original adjacency matrix *Y* is revised according to the following formula.

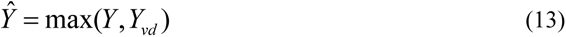

where

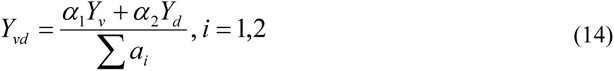

where *a_i_* is the weight coefficient for *Y_v_* and *Y_d_*, which are set to equal values in this study.

### 2.5 ILRLSVDA

Inspired by the Laplacian Regularized Least Squares (LapRLS) model (29), we propose an Improved Laplacian Regularized Least Squares (ILRLSVDA) method aimed at enhancing the predictive capability of the drug-virus association model. Unlike the original LapRLS model, our approach incorporates graph regularization to reduce the distance between the potential feature vectors of neighboring drugs and viruses, thereby optimizing the use of sample information to enhance the model’s predictive capability. The general workflow of ILRLSVDA is presented in Figure 1.

**Figure 1.**
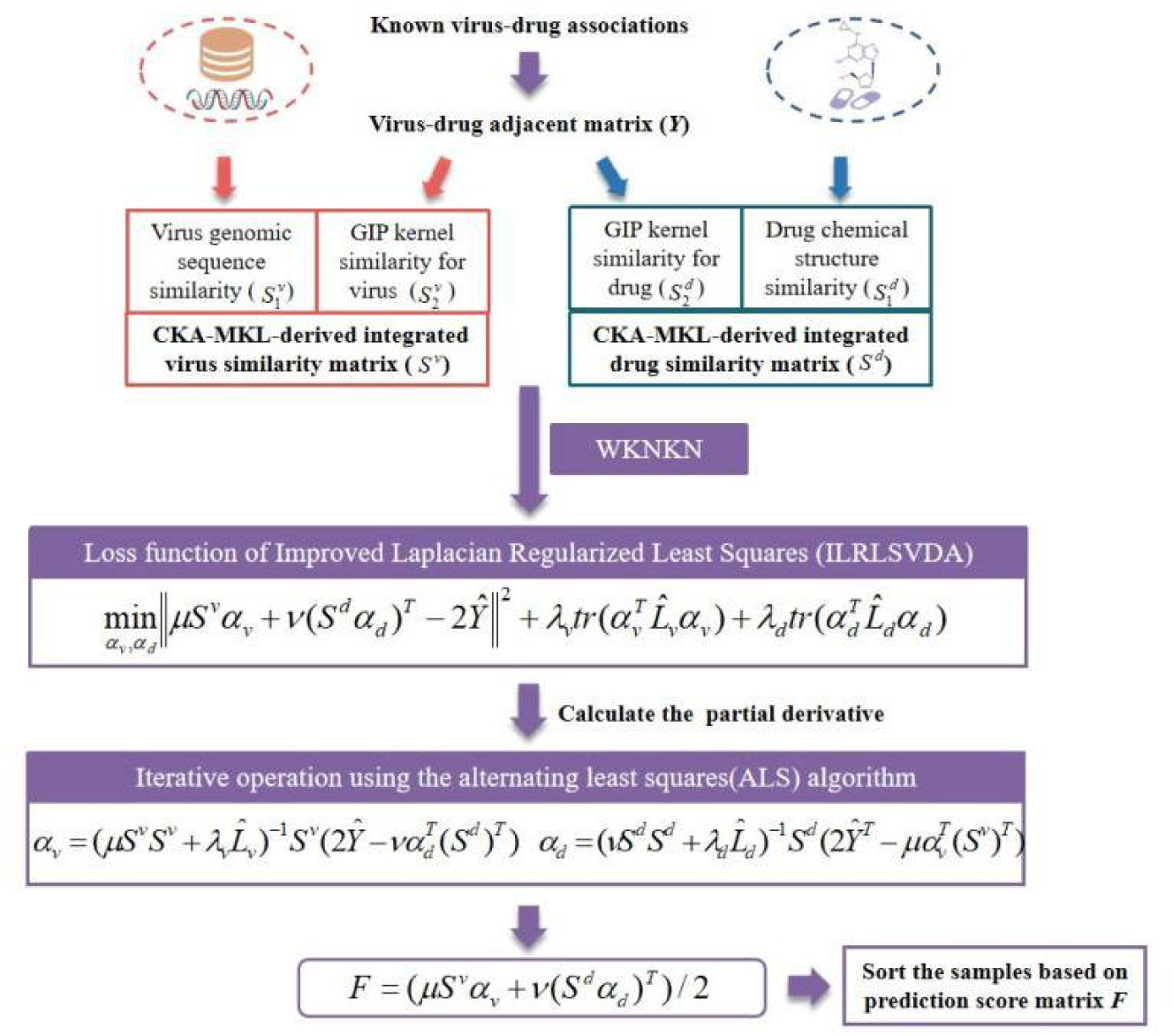
The workflow of the ILRLSVDA method for identifying potential antiviral drugs.

The objective of the ordinary Laplacian Regularized Least Squares method is to determine the optimal matrix by achieving optimization through minimizing the following expression.

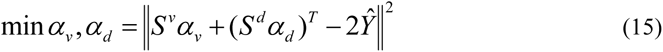

where 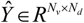 represents the adjacency matrix of drug-virus associations and where 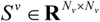 and 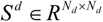 denote the similarities among drugs and viruses, respectively. Additionally, *α_v_* and *α_d_* are trainable matrices that map the similarity matrices to the latent feature space, capturing the relationships between drugs and viruses.

To further improve the model, we introduce graph regularization terms to reduce the distance between the potential feature vectors of adjacent drugs and viruses. The definition of the loss function is as follows.

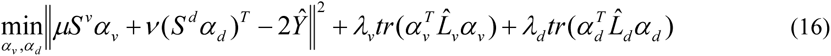

where *L_v_* and *L_d_* are the normalized Laplacian matrices for viruses and drugs, respectively, given by

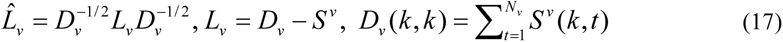

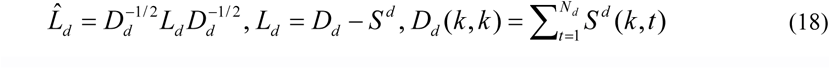

where *λ_v_* and *λ_d_* represent the coefficients of the regularization terms, controlling the influence of graph regularization. The parameters *μ* and *ν* are the target space coefficients for viruses and drugs, respectively, satisfying *μ* + *ν* = 2.

The iterative function can be derived by computing the partial derivatives. During the optimization phase, one variable is fixed, and we calculate the partial derivative of the loss function concerning the other. The partial derivative with respect to *α_v_* is given as follows.

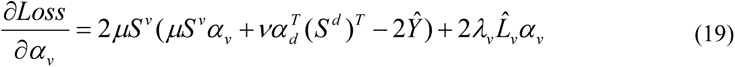

By setting 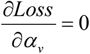, we obtain

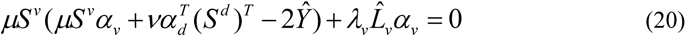

which simplifies to

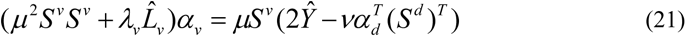

Thus, *α_v_* can be expressed as

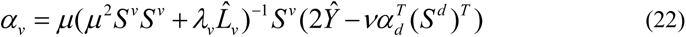

Similarly, the partial derivative with respect to *α_d_* is given as

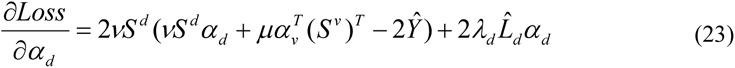

By setting 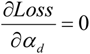, we obtain

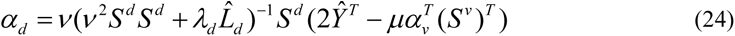

The final predictive score matrix is obtained by estimating *α_v_* and *α_d_* via the Alternating Least Squares (ALS) algorithm, which iterates until the loss function converges to the threshold of 10^--6^. Finally, by combining the results for viruses and drugs, the ultimate prediction score matrix *F* is derived as follows.

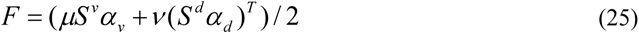

### 2.6 Evaluation methods and metrics

We evaluate the performance of the ILRLSVDA through the 5CV and LOOCV procedures. In the 5-fold cross-validation experiment, the known interacting drug-virus pairs are randomly separated into five equal segments. In every iteration, four portions are allocated for model training, whereas the leftover portion functions as the test set. This operation is repeated five times. In the LOOCV approach, each known association of VDA is sequentially excluded to independently evaluate the model’s performance. Each individual sample is excluded from the training set, and the remaining samples are utilized for model training. The process is repeated until the validation samples in the datasets have been used as the validation set. The leave-one-out cross-validation technique encompasses both global and local versions. In global LOOCV, the test sample is compared against all unknown samples in the dataset, whereas in local LOOCV, the comparison is restricted to unknown samples associated with the same virus, allowing for a more localized evaluation of the test sample’s ranking. LOOCV offers a comprehensive evaluation of the model’s generalization ability.

To evaluate the classification models, we utilize the receiver operating characteristic (ROC) curve along with its corresponding area under the curve (AUC) as key evaluation metrics. The ROC graph is constructed by plotting the false positive rate (FPR) and true positive rate (TPR) across various ranking thresholds, where the TPR is used as the y-axis and the FPR is used as the x-axis (30). The AUC represents the area beneath the ROC curve, offering a consolidated scalar measure to encapsulate the model’s overall performance. A higher AUC value suggests superior predictive accuracy. Additionally, we evaluate the models via other performance metrics, such as the precision-recall (PR) and the precision-recall curve (AUPR). The PR curve displays recall on the x-axis and precision on the y-axis, providing a complementary perspective to the ROC curve. The area under the AUPR is especially beneficial for imbalanced datasets.

We also compute the following metrics to thoroughly evaluate the model’s performance.

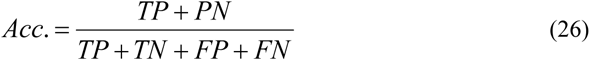

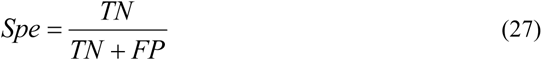

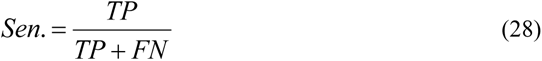

where *TP*, *TN*, *FP*, and *FN* denote true positives, true negatives, false positives, and false negatives, respectively.

## 3. Results

### 3.1 VDA datasets

The datasets utilized in this study are collected from relevant literature through text mining techniques. The first dataset comprises 455 drug-virus associations involving 34 viruses and 219 drugs and was selected from the Human Drug-Virus Database (HDVD) (15). The second dataset, VDA1 (19), is constructed on the basis of 96 identified interactions between 11 viruses and 78 small-molecule drugs sourced from the DrugBank (31), NCBI (32), and PubMed (33) datasets. The third dataset, VDA2 (34), includes 770 experimentally validated associations between 69 viruses and 128 drugs. Table 1 summarizes the details of these three datasets.

**Table 1.** The statistics of the HDVD, VDA1 and VDA2 used in the experiment.

| Datasets | Viruses | Drugs | VDAs |
|---|---|---|---|
| HDVD | 34 | 219 | 455 |
| VDA1 | 11 | 78 | 96 |
| VDA2 | 69 | 128 | 770 |

### 3.2 Comparison with previous studies

In the cross-validation experiment, we conduct a comparative analysis to evaluate the performance of ILRLSVDA against six leading antivirus computational models: VDA-GKSBMF (35), SCPMF (15), VDA-KATZ (36), VDA-RWLRLS (11), IRNMF (37), and VDA-RWR (13). For a fair comparison, we adopt default parameters provided in the original papers and evaluate all the models on the VDA1, VDA2, and HDVD datasets. This approach ensures consistency in experimental settings and objectivity in performance evaluation. The input features of all baseline methods include Gaussian interaction profile kernel similarities of viruses and drugs.

### 3.3 Comparison results of diverse methods

Table 2 presents the outcomes from the 5-fold cross-validation procedure, with the top and second-top results marked in bold and underlined, respectively. The AUC values of ILRLSVDA are 0.9288, 0.8870, and 0.9115 for the HDVD, VDA1, and VDA2 datasets, all of which surpass the performance of all competing models. The AUPR values of the HDVD, VDA1 and VDA2 datasets are 0.5213, 0.5236 and 0.4929. SCPMF demonstrates superior performance only in a few specific metrics, whereas ILRLSVDA achieves the best results in the vast majority of other cases across all three datasets. Given that the AUC and AUPR values are widely regarded as more critical assessment metrics than other metrics, such as accuracy, specificity, and recall, ILRLSVDA outperforms all other baseline methods across the three datasets in most evaluation metrics, thus being considered superior in identifying potential virus-drug associations.

**Table 2.** Performance comparison of 5-fold cross-validation across three datasets.

| **Methods/datasets** | **HDVD** |  |  |  |  | **VDA1** |  |  |  |  | **VDA2** |  |  |  |  |
|  | **AUC** | **AUPR** | **Acc.** | **Spe.** | **Rec.** | **AUC** | **AUPR** | **Acc.** | **Spe.** | **Rec.** | **AUC** | **AUPR** | **Acc.** | **Spe.** | **Rec.** |
|---|---|---|---|---|---|---|---|---|---|---|---|---|---|---|---|
| VDA-GKSBMF | 0.8826 | 0.3510 | 0.9187 | 0.9439 | 0.5315 | 0.8282 | 0.2848 | 0.8329 | 0.8494 | 0.6885 | 0.8660 | 0.3612 | 0.8899 | 0.9208 | 0.5666 |
| SCPMF | 0.8243 | 0.3137 | 0.9357 | **0.9697** | 0.4125 | 0.8534 | **0.5708** | **0.9366** | **0.9781** | 0.5729 | 0.7880 | 0.2481 | 0.8570 | 0.8933 | 0.4762 |
| VDA-KATZ | 0.8223 | 0.1857 | 0.8490 | 0.8668 | 0.5760 | 0.8625 | 0.5028 | 0.9102 | 0.9485 | 0.5748 | 0.8105 | 0.2132 | 0.8288 | 0.8579 | 0.5242 |
| VDA-RWLRLS | 0.8211 | 0.1852 | 0.8499 | 0.8680 | 0.5725 | 0.8650 | 0.5046 | 0.9132 | 0.9533 | 0.5623 | 0.8109 | 0.2150 | 0.8267 | 0.8547 | 0.5337 |
| IRNMF | 0.8058 | 0.1705 | 0.8417 | 0.8600 | 0.5605 | 0.7735 | 0.2449 | 0.8745 | 0.9283 | 0.4040 | 0.8162 | 0.2413 | 0.8401 | 0.8657 | 0.5716 |
| VDA-RWR | 0.7241 | 0.1443 | 0.9088 | 0.9519 | 0.2473 | 0.8668 | 0.3933 | 0.8942 | 0.9282 | 0.5971 | 0.6679 | 0.0961 | 0.7145 | 0.7352 | 0.4978 |
| ILRLSVDA(ours) | **0.9288** | **0.5213** | **0.9504** | 0.9675 | **0.6882** | **0.8870** | 0.5236 | 0.9035 | 0.9245 | **0.7196** | **0.9115** | **0.4929** | **0.9201** | **0.9458** | **0.6511** |

The ROC curves for the global and local LOOCVs across the three datasets are plotted in Figure 2, and the AUPR curves are plotted in Figure 3. As shown, the ROC curves of our model are consistently above those of the other models in both the global and local LOOCVs. Additionally, the comprehensive evaluation for all methods across every key metric is detailed in Tables 3 and 4. For both the global and local LOOCVs, our model achieves the highest AUC values, 0.9875, 0.9872 for HDVD, 0.9671, 0.9709 for VDA1, and 0.9685, 0.9650 for VDA2. Furthermore, the AUPR values of the global and local LOOCVs are 0.7661, 0.4658 in HDVD, 0.4681, 0.4107 in VDA1 and 0.7809, 0.4495 in VDA2. Overall, these results significantly exceed those of the baseline methods, demonstrating the validity of our model’s ability to predict latent drug-virus associations.

**Figure 2.**
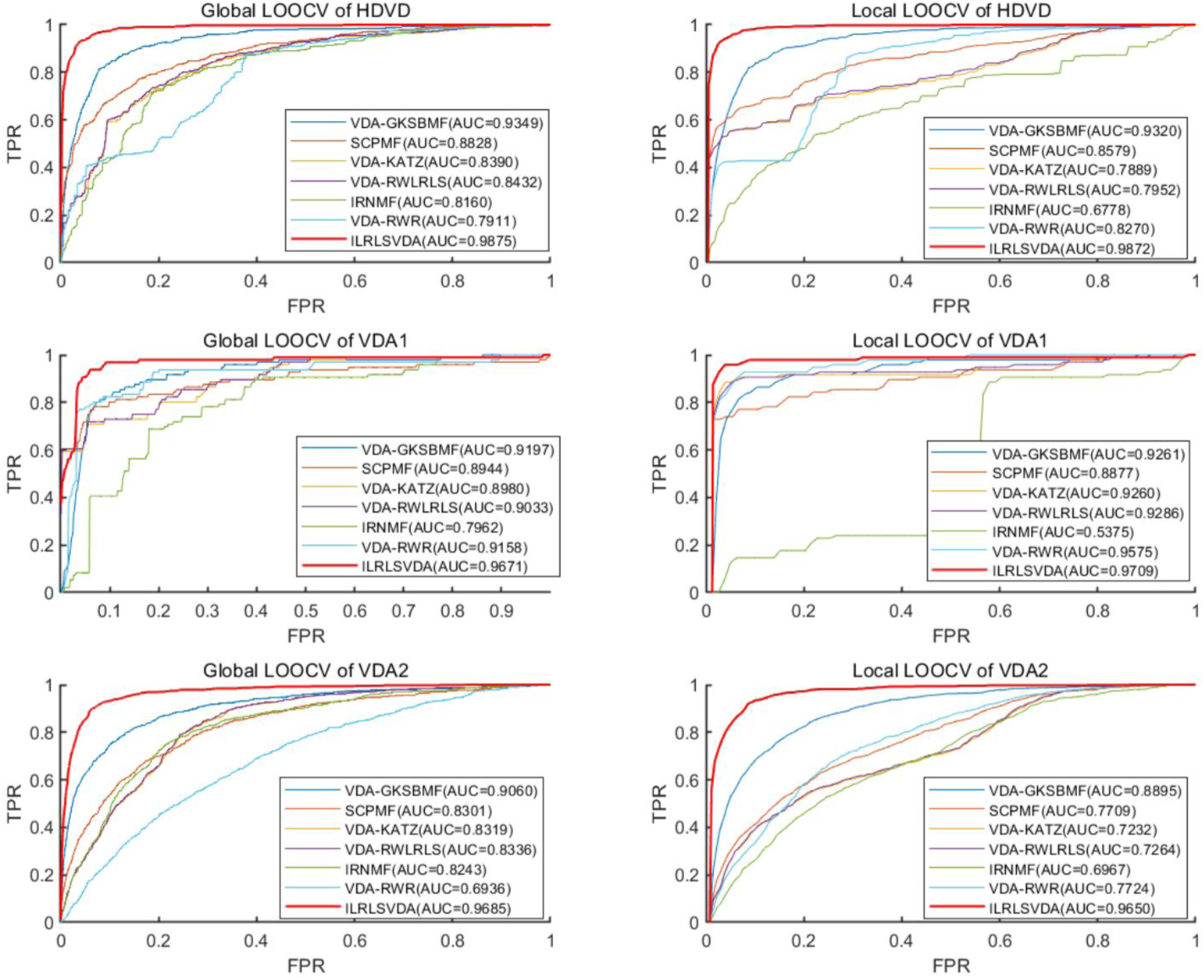
ROC curves obtained via ILRLSVDA and other competing methods on three datasets on the basis of global and local LOOCVs.

**Figure 3.**
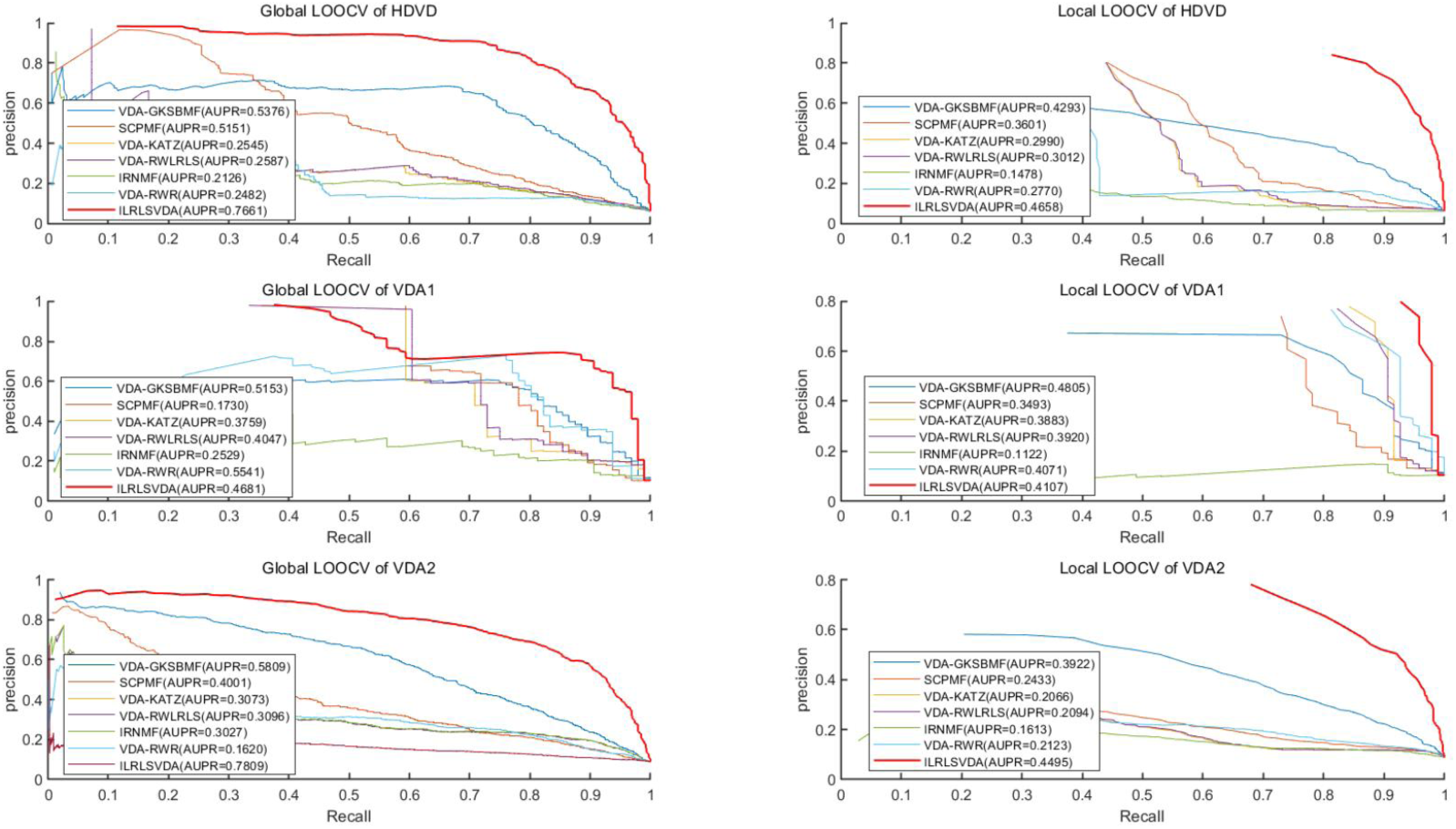
PR curves obtained via ILRLSVDA and compared with benchmark approaches through three datasets on the basis of global and local LOOCVs.

**Table 3.** Comparison of performance metrics between the ILRLSVDA and baseline methods in terms of global LOOCV across three datasets.

| **Methods/datasets** | **HDVD** |  |  |  |  | **VDA1** |  |  |  |  | **VDA2** |  |  |  |  |
|  | **AUC** | **AUPR** | **Acc.** | **Spe.** | **Rec.** | **AUC** | **AUPR** | **Acc.** | **Spe.** | **Rec.** | **AUC** | **AUPR** | **Acc.** | **Spe.** | **Rec.** |
|---|---|---|---|---|---|---|---|---|---|---|---|---|---|---|---|
| VDA-GKSBMF | 0.9349 | 0.5376 | 0.9386 | 0.9578 | 0.6440 | 0.9197 | 0.5153 | 0.9239 | 0.9437 | 0.7500 | 0.9060 | 0.5809 | 0.9319 | **0.9668** | 0.5662 |
| SCPMF | 0.8828 | 0.5151 | 0.9433 | 0.9723 | 0.4967 | 0.8944 | 0.1730 | **0.9568** | **0.9983** | 0.5938 | 0.8301 | 0.4001 | 0.8764 | 0.9110 | 0.5143 |
| VDA-KATZ | 0.8390 | 0.2545 | 0.8863 | 0.9055 | 0.5912 | 0.8980 | 0.3759 | 0.9558 | 0.9971 | 0.5938 | 0.8319 | 0.3073 | 0.8525 | 0.8874 | 0.4870 |
| VDA-RWLRLS | 0.8432 | 0.2587 | 0.8855 | 0.9041 | 0.6000 | 0.9033 | 0.4047 | 0.9568 | 0.9971 | 0.6042 | 0.8336 | 0.3096 | 0.8529 | 0.8872 | 0.4935 |
| IRNMF | 0.8160 | 0.2126 | 0.8087 | 0.8153 | 0.7077 | 0.7962 | 0.2529 | 0.8850 | 0.9398 | 0.4063 | 0.8243 | 0.3027 | 0.8524 | 0.8811 | 0.5519 |
| VDA-RWR | 0.7911 | 0.2482 | 0.9144 | 0.9474 | 0.4066 | 0.9158 | **0.5541** | 0.9463 | 0.9676 | 0.7604 | 0.6936 | 0.1620 | 0.7683 | 0.7980 | 0.4571 |
| ILRLSVDA(ours) | **0.9875** | **0.7661** | **0.9782** | **0.9908** | **0.7846** | **0.9671** | 0.4681 | 0.9550 | 0.9630 | **0.8854** | **0.9685** | **0.7809** | **0.9508** | 0.9644 | **0.8091** |

**Table 4.** Comparison of performance metrics between the ILRLSVDA and baseline methods in terms of local LOOCV across three datasets.

| **Methods/datasets** | **HDVD** |  |  |  |  | **VDA1** |  |  |  |  | **VDA2** |  |  |  |  |
|  | **AUC** | **AUPR** | **Acc.** | **Spe.** | **Rec.** | **AUC** | **AUPR** | **Acc.** | **Spe.** | **Rec.** | **AUC** | **AUPR** | **Acc.** | **Spe.** | **Rec.** |
|---|---|---|---|---|---|---|---|---|---|---|---|---|---|---|---|
| VDA-GKSBMF | 0.9320 | 0.4293 | 0.9286 | 0.9438 | 0.6945 | 0.9261 | **0.4805** | 0.9346 | 0.9581 | 0.7292 | 0.8895 | 0.3922 | 0.8993 | 0.9267 | 0.6130 |
| SCPMF | 0.8579 | 0.3601 | 0.9540 | 0.9797 | 0.5582 | 0.8877 | 0.3493 | 0.9461 | 0.9709 | 0.7292 | 0.7709 | 0.2433 | 0.8821 | 0.9325 | 0.3545 |
| VDA-KATZ | 0.7889 | 0.2990 | 0.9591 | **0.9929** | 0.4396 | 0.9260 | 0.3883 | 0.9592 | 0.9724 | 0.8438 | 0.7232 | 0.2066 | 0.8569 | 0.9015 | 0.3896 |
| VDA-RWLRLS | 0.7952 | 0.3012 | 0.9591 | **0.9929** | 0.4396 | 0.9286 | 0.3920 | 0.9568 | 0.9721 | 0.8229 | 0.7264 | 0.2094 | 0.8628 | 0.9092 | 0.3766 |
| IRNMF | 0.6778 | 0.1478 | 0.9081 | 0.9509 | 0.2505 | 0.5375 | 0.1122 | 0.4692 | 0.4216 | 0.8854 | 0.6967 | 0.1613 | 0.7829 | 0.8159 | 0.4377 |
| VDA-RWR | 0.8270 | 0.2770 | 0.9396 | 0.9744 | 0.4044 | 0.9575 | 0.4071 | 0.9556 | 0.9720 | 0.8125 | 0.7724 | 0.2123 | 0.7823 | 0.8014 | 0.5818 |
| ILRLSVDA(ours) | **0.9872** | **0.4658** | **0.9787** | 0.9857 | **0.8703** | **0.9709** | 0.4107 | **0.9687** | **0.9734** | **0.9271** | **0.9650** | **0.4495** | **0.9529** | **0.9744** | **0.7273** |

### 3.4 Case study

To further evaluate the efficacy of the ILRLSVDA, we conducted case studies to predict unknown antiviral drugs for HCV and SARS. Using established drug-virus associations as training data, we evaluated potential associations across three datasets. The prediction scores are subsequently ranked, identifying the top 10 drug candidates for each viral target. We further confirmed the effectiveness of the drug through a literature review.

HCV is a spherical virus with a single-stranded positive-sense RNA genome and a diameter of less than 80 nanometers (38). It can induce chronic inflammation, necrosis, and fibrosis of the liver (39). For HCV, in Table 5, the top 10 drugs identified by the model from the three datasets are analyzed. All ten drugs in HDVD and VDA1 have been proven in the literature to be effective against the virus, and seven drugs in VDA2 have also been confirmed.

**Table 5.** Predicted top 10 drug candidates for HCV infection across three datasets with supporting evidence.

| datasets | rank | drugs | Evidence（PMID） |
|---|---|---|---|
| HDVD | 1 | Grazoprevir | 31599455 |
|  | 2 | Voxilaprevir | 37424500 |
|  | 3 | Elbasvir | 33428488 |
|  | 4 | Ledipasvir | 25837989 |
|  | 5 | Daclatasvir | 30717681 |
|  | 6 | Glecaprevir | 31537106 |
|  | 7 | Asunaprevir | 26177803 |
|  | 8 | Pibrentasvir | 31537106 |
|  | 9 | Velpatasvir | 37424500 |
|  | 10 | Ribavirin | 12187507 |
| VDA1 | 1 | Ledipasvir | 25837989 |
|  | 2 | Elbasvir | 33428488 |
|  | 3 | Grazoprevir | 31599455 |
|  | 4 | Voxilaprevir | 37424500 |
|  | 5 | Daclatasvir | 30717681 |
|  | 6 | Glecaprevir | 31537106 |
|  | 7 | Pibrentasvir | 31537106 |
|  | 8 | Velpatasvir | 37424500 |
|  | 9 | Asunaprevir | 26177803 |
|  | 10 | Simeprevir | 28520373 |
| VDA2 | 1 | Cyclosporine | 25708713 |
|  | 2 | Nitazoxanide | 26640956 |
|  | 3 | Camptothecin | 26045353 |
|  | 4 | Amiodarone | 23659500 |
|  | 5 | Amodiaquine | Unconfirmed |
|  | 6 | Alisporivir | 23440335 |
|  | 7 | Dibucaine | Unconfirmed |
|  | 8 | Tilorone (Amixin) | Unconfirmed |
|  | 9 | Sunitinib | 28240606 |
|  | 10 | Topotecan | 23529728 |

SARS, another single-stranded positive-sense RNA virus, has a spherical morphology with a diameter of approximately 125 nanometers (40). It is characterized by its acute onset, rapid transmission (41), and high fatality rate, with significant pathological changes observed in the lungs of infected patients (42). We also analyzed the top 10 drugs identified by the model against SARS. The results shown in Table 6 indicate that five of ten of these drugs have been confirmed in the literature in HDVD, eight in VDA1 and six in VDA2. Thus, the model demonstrates its ability to identify prospective drug-virus associations via the effectiveness of ILRLSVDA.

**Table 6.** Predicted top 10 drug candidates for SARS infection across the HDVD, VDA1, and VDA2 datasets with supporting evidence.

| datasets | rank | drugs | Evidence（PMID） |
|---|---|---|---|
| HDVD | 1 | Chlorpromazine | 17522231 |
|  | 2 | Triflupromazine Hydrochloride | unconfirmed |
|  | 3 | Clomipramine Hydrochloride | unconfirmed |
|  | 4 | Ribavirin | 15607755 |
|  | 5 | Promethazine Hydrochloride | unconfirmed |
|  | 6 | Mizoribine | 15911031 |
|  | 7 | Quercetin | 17046271 |
|  | 8 | Myricetin | 22578462 |
|  | 9 | Toremifene | unconfirmed |
|  | 10 | Tamoxifen | unconfirmed |
| VDA1 | 1 | Ribavirin | 15607755 |
|  | 2 | Mizoribine | 15911031 |
|  | 3 | Pyrazofurin | unconfirmed |
|  | 4 | Rhoifolin | 33425427 |
|  | 5 | Remdesivir | 30974127 |
|  | 6 | Herbacetin | 32746637 |
|  | 7 | 6-azauridine | 12814717 |
|  | 8 | Mycophenolic_acid | unconfirmed |
|  | 9 | Glycyrrhizin | 36467615 |
|  | 10 | Chloroquine | 16115318 |
| VDA2 | 1 | Dalbavancin | 33262453 |
|  | 2 | Teicoplanin | 36163239 |
|  | 3 | Chlorpromazine | 17522231 |
|  | 4 | Oritavancin | unconfirmed |
|  | 5 | Chloroquine | 16115318 |
|  | 6 | Telavancin | unconfirmed |
|  | 7 | Cyclosporine | 34483914 |
|  | 8 | Clomipramine | 37137298 |
|  | 9 | Alisporivir | 27840112 |
|  | 10 | Toremifene | unconfirmed |

Overall, the high prediction accuracy underscores the potential of ILRLSVDA as a reliable tool for identifying novel drug-virus associations.

### 3.5 *De novo* virus-drug association prediction

To evaluate the ability of ILRLSVDA to identify prospective indications for novel viruses, we conducted a *de novo* case study test. In this scenario, one virus is selected, and all its associated virus-drug associations are removed; then, the other known associations serve as training samples. Taking COVID-19 as an example, we apply the ILRLSVDA to predict the drugs associated with SARS-CoV-2 and rank potential antiviral drugs.

Table 7 presents the prediction results, with ten of the top ten identified SARS-CoV-2 antiviral candidates from both the HDVD and VDA2 datasets confirmed by clinical trials or supported by evidence from the literature. In the VDA1 datasets, 5 out of the top ten predicted drugs are validated, which is probably due to their relatively small size. The experimental results indicate that ILRLSVDA provides a practical method to rank potential drugs for repurposing for COVID-19. Overall, the strong predictive performance indicates that ILRLSVDA is also applicable to drugs.

**Table 7.** Predicted top 10 drug candidates for SARS-CoV-2 from *de novo* tests across the HDVD, VDA1, and VDA2 datasets with supporting evidence.

| datasets | rank | drugs | Evidence（PMID） |
|---|---|---|---|
| HDVD | 1 | Darunavir | 36575695 |
|  | 2 | Chlorpromazine | 37006620 |
|  | 3 | Amantadine | 35390511 |
|  | 4 | Ribavirin | 33689451 |
|  | 5 | Chlorpromazine | 37006620 |
|  | 6 | Amantadine | 35390511 |
|  | 7 | Amantadine | 35390511 |
|  | 8 | N4-Hydroxycytidine | 35492218 |
|  | 9 | Peramivir | 33078827 |
|  | 10 | Zanamivir | Unconfirmed |
| VDA1 | 1 | Emtricitabine | 34222849 |
|  | 2 | Ribavirin | 33689451 |
|  | 3 | Ritonavir | Unconfirmed |
|  | 4 | zidovudine | Unconfirmed |
|  | 5 | Lopinavir | 32251767 |
|  | 6 | Oseltamivir | 34375967, 32571773 |
|  | 7 | Darunavir | 36575695 |
|  | 8 | Ledipasvir | Unconfirmed |
|  | 9 | Cobicistat | Unconfirmed |
|  | 10 | Elbasvir | Unconfirmed |
| VDA2 | 1 | Niclosamide | 34664162 |
|  | 2 | Amodiaquine | 36332361 |
|  | 3 | Cyclosporine | 35536669 |
|  | 4 | Cyclosporine | 35536669 |
|  | 5 | Chloroquine | 33906514 |
|  | 6 | Amodiaquine | 36332361 |
|  | 7 | Dalbavancin | 33262453 |
|  | 8 | Cyclosporine | 35536669 |
|  | 9 | Tamoxifen | 34934049 |
|  | 10 | Teicoplanin | 36163239 |

### 3.6 Molecular docking

To further evaluate the effectiveness of ILRLSVDA, we performed molecular docking analyses to assess the binding latent capacity of selected drugs against SARS-CoV-2. Molecular docking provides a detailed depiction of small molecule dynamics within the binding pockets of target proteins, simulating interactions at the atomic scale. Specifically, the configuration of the spike receptor-binding domain with SARS-CoV-2 complexed with ACE2 (PDB ID: 6M0J) was obtained from the *RCSB Protein Data Bank*. The chemical formulas of the selected drugs were retrieved from *DrugBank* in PDB format. Using *AutoDockTools* as the search algorithm, we defined the complete spike protein as the docking box. The docking experiments are then performed via *AutoDock* software, with the spike-ACE2 complex as the receptor and each drug as a ligand (43, 44). For each drug, we calculate the Vina score with the SARS-CoV-2 spike protein to assess the binding energy. The Vina score reflects the binding affinity, with lower values indicating tighter binding.

We conducted molecular docking analyses on six unconfirmed drug candidates identified for SARS-CoV-2 from the case study in Table 7 to assess the binding affinity of drugs and their potential as therapeutic agents. The docking results are shown in Figure 4, and the final Vina scores of the six drugs are presented in Table 8. Among these compounds, cobicistat, elbasvir, and ledipasvir presented the lowest binding energies of −10.8 kcal/mol, −10.7 kcal/mol, and −10.7 kcal/mol, respectively. The other three drugs, ritonavir, zanamivir, and zidovudine, have binding energies of −8.9 kcal/mol, −6.8 kcal/mol, and −7.2 kcal/mol, respectively. The lower binding energies suggest potential stronger binding to SARS-CoV-2 spike protein, though experimental validation is needed to confirm these interactions. These molecular docking results support ILRLSVDA as a screening tool for antiviral candidates.

**Figure 4.**
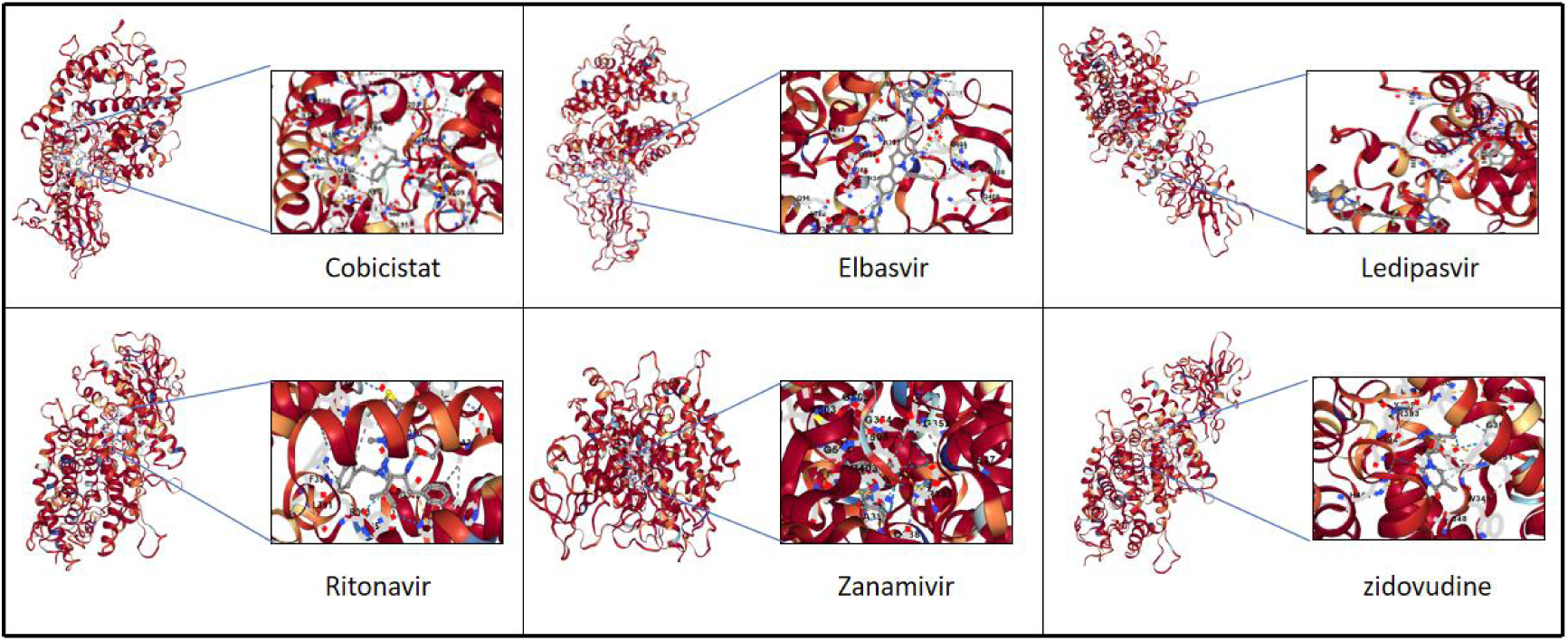
Molecular docking of six unconfirmed drugs targeting the binding interface between SARS-CoV-2 spike protein and ACE2.

**Table 8.** The Vina scores of six unconfirmed drugs against SARS-CoV-2 in the molecular docking analysis.

| drugs | Vina score (kcal/mol) |
|---|---|
| Cobicistat | -10.8 |
| Elbasvir | -10.7 |
| Ledipasvir | -10.7 |
| Ritonavir | -8.9 |
| Zanamivir | -6.8 |
| zidovudine | -7.2 |

## 4. Discussion

Viruses consistently lead to significant global health emergencies and remain a considerable danger to human populations. Biological experimental research typically involves significant risks and investments, with substantial time and financial commitments that may not guarantee the desired outcomes. To address these challenges, computational methods have emerged as practical alternatives, leveraging extensive biological and structural databases with high-performance computing capabilities to predict drugs against specific viruses more efficiently.

In this research, we propose an Improved Laplacian Regularized Least Squares model to identify potential antiviral drugs. In our model, we obtain comprehensive similarity matrices for viruses and drugs through the integration of genomic sequence and chemical structure similarities, augmented by Gaussian interaction profile kernel similarity techniques, and processed via CKA-MKL. We subsequently formulate the initial adjacency matrix by aggregating known virus-drug interaction data. We employ the WKNKN methodology to refine the adjacency matrix, generating an optimized adjacency representation. Ultimately, the proposed ILRLSVDA approach minimizes the objective function, deriving the predictive score matrix through iterative computations. To assess the effectiveness of ILRLSVDA, we conduct a comparative experiment with six established computational approaches using 5CV and local LOOCV methodologies. The results consistently demonstrate that our ILRLSVDA model outperforms these traditional methods in terms of performance. Moreover, we conduct a case study on HCV and SARS, where most of the top ten drugs identified by ILRLSVDA for each dataset are validated through a literature review. Additionally, *de novo* validation is carried out on the SARS-CoV-2 virus, and the results similarly demonstrate the effectiveness of our model. For drugs lacking supporting evidence, molecular docking is performed, and a lower binding energy suggests their possible effectiveness against SARS-CoV-2. The case study and molecular docking results both indicate that our model demonstrates strong performance.

The exceptional performance of ILRLSVDA in drug repurposing can be attributed to multiple factors. First, the model uses CKA-MKL to fuse virus genomic sequence similarity with Gaussian interaction profile kernel similarity for viruses and drug chemical structure similarity with Gaussian interaction profile kernel similarity for drugs. Second, conducting WKNKN augments the information transmitted through the adjacency and similarity matrices, mitigating sparsity and enhancing prediction performance. Third, it possesses the ability to predict drugs associated with novel viruses.

However, our model has several limitations that need to be overcome. The first deficiency lies in the lack of tailored parameter optimization strategies that specifically incorporate the unique characteristics of the datasets. Instead, a generic approach that uses grid search is adopted as the default method. Another notable deficiency is the higher recall of the L_2_ norm to noise, which can deteriorate the predictive performance of the model. To enhance and optimize our approach, we plan to integrate diverse biomedical data, such as signaling pathway and protein structure data, to increase the accuracy of predictions.

## Abbreviations

5-CV: 5-fold cross-validation
ALS: Alternating Least Squares
AUC: area under the curve
AUPR: precision-recall curve
CKA-MKL: Centered Kernel Alignment with Multiple Kernel Learning
CoVs: Coronaviruses
FPR: false positive rate
HDVD: Human Drug-Virus Database
ILRLSVDA: Improved Laplacian Regularized Least Squares for Virus-Drug Association prediction
LapRLS: Laplacian Regularized Least Squares
LOOCV: leave-one-out cross-validation
MACCS: Molecular Access System
MERS: Middle East respiratory syndrome
PR: precision-recall
ROC: receiver operating characteristic
SARS: severe acute respiratory syndrome
TPR: true positive rate
VDA: Virus-Drug Association
WKNKN: Weighted K-Nearest Known Neighbors

## Ethics approval and consent to participate

Not applicable.

## Consent for publication

Not applicable.

## Availability of data and material

HDVD was assembled from experimentally validated drug-virus interaction entries collected from relevant published literature using text mining technology. VDA1 was collected from the DrugBank, NCBI, and PubMed datasets. VDA2 was collected from the DrugVirus.info database, and the download link is https://drugvirus.info/.

The atomic coordinates for the SARS-CoV-2 spike receptor-binding domain (RBD) complexed with ACE2 were obtained from the RCSB Protein Data Bank (PDB ID: 6M0J). The 3D structures of the drugs were obtained from PubChem, with the corresponding Compound IDs (CIDs) provided in Supplementary file 1.

## Authors’ contributions

Y.W., B.L. and Q.Z. performed data analysis and experiments. Y.W. and Y.F. processed the data and assisted in the computational work. Y.W. and Z.X. contributed to the interpretation of results and provided valuable suggestions. Y.W. drafted the manuscript. Y.T. conceived and supervised the study. All authors read and approved the final manuscript.

## Acknowledgements

We would like to thank anonymous reviewers for their time and effort in reviewing this paper.

